# A scalable cell line-derived MVA vaccine induces robust immunogenicity and confers protection against monkeypox virus in preclinical models

**DOI:** 10.64898/2026.12.16.773191

**Authors:** Clémentine Spring-Giusti, Hakim Makhloufi, Jean-Baptiste Marchand, Patricia Kleinpeter, Véronique Koerper, Christelle Remy, Sanjay Sarkar, Bhavna Chawla, Geneviève Inschauspé, Katell Bidet Huang, Nathalie Silvestre

**Author notes:** Correspondence: Nathalie Silvestre, Transgene, Illkirch-Graffenstaden, France.

## Abstract

The resurgence of mpox as a recurring public health threat and the persistent biodefence needs related to smallpox highlight the importance of scalable and cost-effective manufacturing platforms for vaccines against orthopoxviruses. Here, we evaluated TG-MVA_CL, a Modified Vaccinia Ankara (MVA) vaccine produced using the continuous avian AGE1.CR.pIX cell line, and compared its immunogenicity, efficacy, and safety with a conventional chicken embryo fibroblast (CEF) - produced counterpart (TG-MVA_CEF) and the licensed MVA-BN vaccine in preclinical models. In BALB/c mice all three vaccines developed similar levels of vaccinia virus (VACV)-specific neutralizing antibodies (Nab) and T-cells response. The vaccines induced comparable protection against a highly pathogenic monkeypox virus (MPXV) clade Ia in lethal challenge models in CAST/Ei mice and non-human primates (NHP). In NHP, all vaccinated animals exhibited markedly attenuated systemic viral burden in blood, a reduced number of lesions and developed broad and comparable vaccine-induced neutralizing and binding antibody responses against VACV and MPXV antigens as well as cellular immune response. Safety assessments, including clinical observations, local reactogenicity, hematology, and serum biochemistry, demonstrated a favorable and comparable safety profile across the three MVA-based vaccines, regardless of the manufacturing platform.

Collectively, these findings demonstrate that transition of TG-MVA manufacturing to the AGE1.CR.pIX cell line preserves the immunogenicity, protective efficacy, and safety profile of the vaccine while providing a scalable production platform to support future mpox and smallpox preparedness.

## Introduction

The global vaccination campaign against smallpox using the live orthopox vaccinia virus (VACV) resulted in eradication of the disease in 1980 (1). Interruption of smallpox vaccination following this success has resulted in a progressively increasing proportion of the population lacking immunity to orthopoxviruses. This immunity gap remains an important public health concern because not only smallpox is still considered as a potential bioterrorism threat, but VACV-based vaccination also provides cross-protective immunity against other orthopox viruses (2, 3). Consequently, a decreasing immunity leaves populations more vulnerable to other orthopoxvirus infections, in particular disease triggered by the monkeypox virus (MPXV) (4). Sporadic outbreaks of mpox infections have long been documented in Africa, however recent alarming increase of human-to-human infection cases has resulted in WHO declaring the 2022 mpox outbreak as a public-health emergency of international concern (PHEIC) (5). This outbreak was successfully controlled but soon followed by another major outbreak in the Democratic Republic of Congo (RDC) in 2024. While the 2022 mpox outbreak was associated with a low-mortality MPXV clade IIb strain (6), the second more recent outbreak observed in the RDC involved a MPXV clade Ib strain of greater mortality (7).

These recent mpox outbreaks triggered vaccination campaigns in affected African countries and in at-risk populations in other parts of the world (US, Europe). Three vaccines originally registered for prevention of smallpox also received approval for use in the mpox indication (8) : (i) the second-generation vaccinia-based replicative vaccine ACAM2000, licensed in the US in 2024, (ii) the third-generation LC16m8 replicative but strongly attenuated vaccine based on the VACV strain Lister, licensed in Japan in 2022 and (iii) the third-generation non-replicative vaccinia-derived MVA-BN vaccine, licensed in the United States, France and Canada under the names JYNNEOS, IMVANEX and IMVAMUNE since 2019. The widespread use of ACAM2000 and LC16m8 vaccines is limited by safety concerns in vulnerable populations (9) and a clinical experience restraints beyond the Japanese population (10), respectively. In contrast, the MVA-BN has been evaluated in multiple, large clinical trials conducted in a wide range of countries. These trials have demonstrated strong immunogenicity and a high safety profile of the vaccine across healthy populations and populations considered at risk, such as immunocompromised individuals, children and pregnant women (11–14). Hence, the MVA-BN vaccine has been widely used to mitigate the recent mpox outbreaks (15, 16). Real-world data indicate that the MVA-BN vaccine is highly effective after two doses, displaying 58–87% effectiveness in preventing mpox (17, 14, 18).

One issue revealed during latest vaccination campaigns against mpox was the limited supply of MVA-BN that hampered optimal distribution of the vaccine (Berry et al., 2025, Adepoju et al., 2024). Like previous MVA-vectored vaccines tested in clinical trials to date, the MVA-BN is manufactured using primary cell cultures classically based on chick embryo fibroblasts (CEF). Although supported by extensive experience, production in primary cells presents potential limitations for large-scale manufacturing, including dependence on a continuous supply of suitable primary material, inherent biological variability, and constraints on process standardization and scalability. Production using a well-characterized continuous cell line could offer several advantages, including increased manufacturing scalability, improved vaccine distribution efficiency, and reduced cost of goods.

The AGE1.CR.pIX immortalized duck retinal cell line has emerged as a promising platform to produce recombinant MVA vaccines (19). To date, three recombinant MVA-based vaccines produced in AGE1.CR.pIX have demonstrated favorable safety and immunogenicity profiles in clinical studies: MVA-EBO-Z, an Ebola vaccine expressing the Zaire Ebola virus glycoprotein (20, 21), an influenza vaccine (22, 23) and a cancer vaccine (24). Collectively, these results support the suitability of the AGE1.CR.pIX platform for the manufacturing of recombinant MVA-based vaccines and highlight its potential for scalable vaccine production.

TG-MVA_CEF_ is an MVA-based pox vaccine candidate initially produced in CEF which was previously shown to protect macaques from subsequent rectal MPXV challenge (25). The aim of this study was to evaluate the impact of the switch of the manufacturing process of TG-MVA_CEF_ to an established cell line on the immunogenicity, protective efficacy and safety of the newly produced pox vaccine candidate TG-MVA_CL_. The overall goal of the study is to support the clinical development of TG-MVA_CL_ as a prophylactic vaccine against smallpox and mpox disease.

TG-MVA_CEF_, its counterpart TG-MVA_CL_ produced in the AGE1.CR.pIX cell line, and the commercial MVA-BN produced in CEF were tested in three animal models. In mice, immunogenicity was evaluated in BALB/c while protective efficacy was investigated in the highly MPXV-susceptible CAST/EiJ model using a lethal intranasal MPXV challenge. Subsequently, safety, immunogenicity and protective efficacy were assessed in cynomolgus macaques using a stringent intratracheal MPXV challenge model. Together, these studies provide evidence that the transition to AGE1.CR.pIX cell line production maintains the principal immunological and protective efficacy of traditional MVA-based vaccines produced in CEF.

## Materials and methods

### Cell lines and cell culture

The cell lines A549 (ATCC CCL-185), P815 (ATCC TIB-64), Vero (ATCC CCL-81), VeroE6 (ATCC CRL1586) and U2-OS (ATCC HTB-96) were maintained at 37°C in a humidified chamber in presence of 5% CO2 in the recommended medium supplemented with 10% fetal bovine serum (FBS, Corning) and 40 μg/mL gentamycin (Sigma-Aldrich).

### Viruses

MVATGN33.1 was obtained by two successive terminal dilutions on Chicken Embryo Fibroblasts (CEF) of MVA-575 (provided by Anton Mayr, (Ludwig-Maximilians-Universitat, Munich). The sequence of MVATGN33.1 is available in GenBank (EF675191) and is identical to the sequence of MVA-BN (DQ983238). TG-MVA_CEF_ corresponds to MVATGN33.1 propagated in CEF, purified and formulated using tangential flow filtration. TG-MVA_CL_ corresponds to MVATGN33.1 propagated in suspension cell line AGE1.CR.pIX (ProBioGen, Berlin, Germany), purified and formulated using tangential flow filtration by Reithera s.r.l. (Rome, Italy). Purified stocks of the three viruses were titrated together on BHK21 cells (ATCC CCL-10) using plaque assay. MVA-BN (JYNNEOS) was purchased from Komtur (Freiburg, Germany).

Vaccinia virus (VACV) Western Reserve WR was obtained from ATCC (VR-1354). WR-luciferase expressed a fusion Renilla luciferase-GFP under the control of pH5R promoter and was deleted in thymidine kinase (*J2R*) and in the large subunit of Ribonucleotide reductase (*I4L*) genes.

Clade Ia monkeypox virus (Zaire V79-I-005) and Clade IIb monkeypox virus (hMPXV/USA/MA001/2022) were obtained from BEI resources (NR-21738 and NR-58622, respectively). All manipulations involving MPXV were performed under BSL-3 conditions.

#### Immunogenicity study in BALB/c mice

The study was performed under a protocol approved by the CEEA-0035 (CREMEAS: Strasbourg Animal Experimentation Ethics Committee). Groups of ten female BALB/c mice (Charles River (L’Arbresle, France)) were vaccinated twice at a 3 week-interval with 1×10^7^ PFU of MVA (TG-MVACEF, TG-MVACL or MVA-BN) via subcutaneous route (SC) or mock treated with formulation buffer (SO8: pH 8.0 saline buffer containing 10mM Tris/HCl, 50 g/L saccharose, 10 mM sodium glutamate, 50 mM sodium chloride). Blood samples for humoral immune analysis were collected by retro-orbital bleeding 2 weeks post-booster immunization at Day 42 (D42). Splenocytes for cellular immune analysis were collected at D42 and were isolated by standard procedure (26) after animals were humanely euthanized.

### Luciferase-expressing VACV neutralization (BALB/c mice sample)

Neutralizing antibodies against VACV were quantified using a luciferase-based neutralization assay. Serum samples were heat-inactivated for 30 min at 56°C and serially diluted three-fold (1:10 to 1:2430) in PBS. Diluted sera (25 µL) were incubated in duplicate with 1 × 10^3^ PFU of recombinant luciferase-expressing vaccinia virus WR in 25 µL phenol red-free DMEM supplemented with 40 µg/mL gentamicin for 1 h at 37°C and 5% CO₂. Subsequently, 5 × 10^4^ A549 cells in 50 µL of medium were added to each well and incubated for 20-24 h at 37°C. Virus-only wells and cell-only wells were included as uninhibited and background controls, respectively. Human vaccinia immunoglobulin (EDQM, Y0000502) served as a positive control. Luciferase activity was measured using the Renilla-Glo® Luciferase Assay System (Promega) according to the manufacturer’s instructions and read on a Spark microplate reader (Tecan). Neutralizing antibody titers (NT50) were defined as the reciprocal serum dilution resulting in 50% inhibition of luciferase signal relative to virus-only controls. NT50 values were determined by logarithmic interpolation between the dilutions immediately above and below 50% neutralization. Samples failing to reach 50% neutralization at the lowest dilution tested (1:20) were assigned a value of 14 (LOD/√2) for statistical analyses.

### VACV ELISA

VACV WR was inactivated with hydrogen peroxide as previously described by (27). Briefly, virus diluted to 1 × 10^8^ PFU/mL was incubated with 3% H₂O₂ for 2 h at 20°C. Residual H₂O₂ was quenched with sodium sulfite, and complete inactivation was confirmed by plaque assay on Vero cells. Polysorp ELISA plates were coated overnight at 4°C with 100 µL per well of inactivated WR corresponding to an initial concentration of 3 × 10^6^ PFU/mL in 50 mM carbonate buffer (pH 9.6). Plates were blocked with PBS containing 3% BSA. Mice serum samples were serially diluted two-fold starting at 1:100 in blocking buffer and incubated for 2 h at room temperature. Bound antibodies were detected using HRP-conjugated goat anti-mouse immunoglobulins (Dako, P0447; 1:10,000), followed by TMB substrate development and absorbance measurement at 450 nm after addition of H2SO4. Positive and negative controls consisted of pooled sera from TG-MVA-immunized and non-vaccinated mice, respectively. Antibody titers were determined by interpolation of the reciprocal serum dilution corresponding to an OD450 value of 2. Samples below the cutoff at the lowest dilution tested (1:100) were assigned a titer of 71 (LOD/√2).

### ELISpot (mice splenocytes)

Antigen-specific cellular immune responses were quantified by IFN-γ ELISpot using splenocytes collected individually from vaccinated mice. Splenocytes were isolated by density-gradient centrifugation, erythrocytes were lysed, and lymphocytes were cryopreserved until analysis. On the day of the assay, cells were thawed, rested for 5.5 h in AIM-V medium, and adjusted to 2 × 10^6^ viable cells/mL. Multiscreen-IP plates (Millipore) were coated overnight at 4°C with 100µL of anti-mouse IFN-γ capture antibody (Mabtech AN18, 15 µg/mL). After blocking with culture medium, 2 × 10^5^ splenocytes per well were stimulated in duplicate with VACV- or MVA-specific peptide pools (final peptide concentration: 1 µg/mL per peptide) or with VACV-WR-infected P815 target cells at a 1:1 effector-to-target ratio. Unstimulated cells and non-infected P815 cells served as negative controls. For preparation of target cells, P815 cells were infected with VACV-WR at a multiplicity of infection of 1 and cultured for 5 h prior to use. Following stimulation for 18-20 h at 37°C and 5% CO₂, plates were developed using a biotinylated anti-IFN-γ detection antibody (Mabtech R4-6A2), alkaline phosphatase-conjugated streptavidin, and BCIP/NBT substrate according to the manufacturer’s instructions. Spots were enumerated using an automated ELISpot reader (Cellular Technology Limited) and ImmunoSpot software. Results were expressed as spot-forming units (SFU) per 10^6^ splenocytes. For each animal, antigen-specific responses were calculated as the mean SFU count from duplicate stimulated wells after subtraction of the corresponding background response measured in control wells stimulated with irrelevant peptide or non-infected P815 cells.

#### Protection and immunogenicity study in CAST/EiJ mice

CAST/Ei mouse study was carried out at BIOQUAL Inc. (Rockville, MD). The mouse study was conducted in compliance with local, state, and federal regulations and was approved by BIOQUAL (protocol 25-030) IACUC. Sixty-four male CAST/EiJ mice of 6–9 weeks of age (The Jackson Laboratory (Bar Harbor, ME)), were randomly assigned to four groups (n= 16/group) and vaccinated twice at a 3 week-intervals with 1×10^7^ PFU of MVA (TG-MVA_CEF_, TG-MVA_CL_ or MVA-BN) via SC route or mock treated with formulation buffer S08. On Day 56, i.e. five weeks after the second immunization, all animals were challenged with 1 x 10^5^ PFU of MPXV Zaire 79 virus (Clade Ia) via intranasal (IN) route. Animals were monitored for body weight change, clinical signs of disease, and local injection site reactions. In-life blood collections were performed prior to immunization i.e. Day −1 and three weeks after the second immunization i.e. Day 41. On D 70 i.e. two weeks after MPXV challenge, all surviving animals were humanely euthanized.

### Plaque Reduction Neutralization Test (PRNT) Against MPXV (CAST/EiJ mice)

Neutralizing antibody responses against MPXV Zaire 79 (Clade Ia) were assessed using a plaque reduction neutralization test (PRNT). Vero E6 cells were seeded in 24-well plates and cultured at 37°C, 5% CO2 to 80-95% confluence. Serum samples were heat-inactivated at 56°C for 30 min and serially diluted four-fold in assay medium (DMEM + 2% FBS + 0.5 mg/mL gentamicin), starting at 1:5 (or 1:20 when sample volume was limited). Approximately 30 PFU of MPXV Zaire 79 were added to each serum dilution and incubated overnight (15-18 h) at 2-8°C to allow virus neutralization. Virus-serum mixtures were then transferred in duplicate onto Vero E6 monolayers and incubated for 1 h at 37°C. Following infection, cells were overlaid with methylcellulose-containing medium and incubated for 2 days at 37°C and 5% CO₂. Cells were subsequently fixed and stained with crystal violet, and viral plaques were enumerated. Neutralizing antibody titers (PRNT₅₀) were calculated as the reciprocal serum dilution resulting in a 50% reduction in plaque numbers relative to virus-only control wells. Samples failing to reach 50% neutralization at the lowest dilution tested were assigned a value of 7 (LOD/√2). An MPXV reference antiserum with a predefined PRNT₅₀ titer was included in each assay as a positive control.

#### Clade I MPXV challenge study in Macaques

A non-human primate (NHP) clade I MPXV challenge study was conducted at Southern Research (Birmingham, AB), fully accredited by the Association for Assessment and Accreditation of Laboratory Animal Care (AAALAC) and animal care complied with the Guide for the Care and Use of Laboratory Animals, 8^th^ Editions. The study protocol was reviewed and approved by the Southern Research IACUC (protocol number 25-07-014B). 32 males, MPXV-seronegative cynomolgus macaques aged 2.5-6 years were obtained from Bioculture group (BC US LLC). Vaccinations, physical examinations, blood collection and intratracheal MPXV challenge were performed under anesthesia (10-30 mg/kg ketamine). Following an acclimatation period, animals were vaccinated by SC route with 1 x 10^8^ PFU of MVA (TG-MVA_CEF_, TG-MVA_CL_ or MVA-BN) on Day 0 and boosted on Day 28 or mock treated with formulation buffer S08. On SD 63 animals were challenged with a target dose of 5 × 10^7^ PFU of clade I MPXV (Zaire 79) via the intratracheal route (IT). Up-to 30 days post-infection animals were monitored for mortality and moribundity and clinical signs including fever, weight loss, poxvirus lesions, appetite loss, depression, weakness, dehydration, dyspnea, coughing, eating, nasal or ocular discharge, edema, neurological signs. All animals had blood samples collected on Days −3, 3, 14, 28, 30, 42, 56, 59, 66, 69, 72, 75, 78, 81, 84, 87, 90, and 93 and had throat swabs collected on Days 59, 66, 69, 72, 75, 78, 81, 84, 87, 90, and 93.

### PRNT against MPXV and VACV (NHP samples)

Heat inactivated serum samples were four-fold serially diluted (from 1:5 to 1:5120 for MPXV or 1:10 to 1:10240 for VACV) in DMEM containing 2% FBS and added to an equal volume of a fixed concentration of virus (either MPXV Clade-I, Clade-II or VACV). For clade-I and clade-II MPXV, Zaire-79 and MA-022 strain viruses respectively were used. For VACV, Western Reserve strain was used. The serum-virus was incubated at 37°C to form the neutralization mixture. For MPXV, virus-serum mixture was incubated for 1.5-2.0 hours and for VACV the virus-serum mixture was incubated for 2.0-2.5 hours. Subsequently, 100 µL of each serum-virus mixture was added, in triplicate, to a 24-well plate containing confluent Vero E6 cells (for MPXV assay) or U-2 OS cells (for VACV assay) and incubated at 37°C for about 1-1.5 hours. After virus adsorption, overlay media was added and the plates were further incubated for 60 hours and 96 hours for VACV and MPXV, respectively. Cells were subsequently fixed and stained with crystal violet, and viral plaques were enumerated. As positive and negative controls, mouse anti-VACV L1 monoclonal antibody, Clone 7D11, and naïve non-human primate serum, respectively were used. Neutralization endpoint titers were calculated via regression analysis performed on the percent neutralization against dilutions. Samples failing to reach 50% neutralization at the lowest dilution tested (1:10 for MPVX and 1:20 for VACV) were assigned a value of 7 or 14 (LOD/√2), respectively for statistical analyses.

### IgG antibody quantification assay by MSD (NHP samples)

Cynomolgus macaque sera were screened for quantitative measurement of IgG antibodies to antigens from MPXV and VACV using the V-PLEX Orthopoxvirus Panel 1 (IgG) Kit (Meso Scale Discovery, Rockville, USA: MSD) according to the manufacturer’s instructions. The V-PLEX Orthopoxvirus Panel 1 (IgG) Kit contains MPXV antigens A29, A35, B6, E8, and M1 and VACV antigens A27, A33, B5, D8, and L1. The results were expressed as arbitrary units (AU)/mL.

### ELISpot (NHP PBMC)

Cell-mediated immune responses were assessed by IFN-γ ELISpot using a commercial non-human primate kit (Mabtech ELISpotPRO: Monkey IFN-γ) according to the manufacturer’s instructions. Peripheral blood mononuclear cells (PBMCs) were stimulated overnight with the PepMix™ Pan-Poxviridae Select peptide pool (JPT), comprising 127 HLA class I- and II-restricted poxvirus human T-cell epitopes, the majority of which are conserved across orthopoxviruses, including MPXV, vaccinia virus, and variola virus. PBMCs (0.3-0.5 × 10^6^ cells/well) were incubated in ELISpot plates in the presence of peptide pools. PMA/ionomycin and medium alone served as positive and negative controls, respectively. After incubation, plates were processed according to the manufacturer’s protocol using an alkaline phosphatase-conjugated detection antibody and substrate solution. Spots were enumerated using an automated ELISpot reader (Cellular Technology Limited) and ImmunoSpot software. Results were expressed as spot-forming units (SFU) per 10^6^ splenocytes after subtraction of background values from unstimulated control wells.

### Viral load determination by real-time quantitative PCR (qPCR)

Monkeypox virus (MPXV) DNA was quantified in peripheral blood and throat swab samples using a pan-Orthopox real-time quantitative PCR (qPCR) assay targeting the conserved E9L DNA polymerase gene, as previously described by Kulesh et al. (2004). DNA was extracted from whole blood and throat swabs using QIAamp-based extraction methods (Qiagen). Amplification was performed using the following primers and TaqMan probe targeting the E9L gene: forward primer OPE9L-F1880 (5′-GAACATTTTTGGCAGAGAGAGCC-3′), reverse primer OPE9L-R2057 (5′-CAACTCTTAGCCGAAGCGTATGAG-3′), and probe OPE9L-p1924S (5′-FAM-CAGGCTACCAGTTCAA-3′). qPCR reactions were performed using TaqMan Fast Advanced Master Mix (Applied Biosystems) on a QuantStudio™ 6 Flex Real-Time PCR System. A quantified double-stranded DNA gBlock standard was included in each run to generate a standard curve for absolute quantification. Viral loads were calculated by interpolation from the standard curve and expressed as genome copies per milliliter of blood or per throat swab sample.

### Clinical pathology

Clinical pathology assessments were conducted at baseline and on Days 3, 14, 28, 30, 42, 56, and 59. Clinical chemistry analyses were performed on serum collected in serum separator tubes and included albumin (ALB), globulin (GLOB), albumin/globulin ratio (A/G ratio), alkaline phosphatase (ALP), alanine aminotransferase (ALT), aspartate aminotransferase (AST), blood urea nitrogen (BUN), creatinine (CREA), glucose (GLU), total bilirubin (TBIL), total protein (TP), calcium, sodium (Na), potassium (K), chloride (Cl), and the sodium/potassium ratio (Na/K ratio).

Hematology evaluations were performed on blood collected in K3EDTA tubes and included total leukocyte count (WBC), erythrocyte count (RBC), hemoglobin (Hb), hematocrit (HCT), mean corpuscular volume (MCV), mean corpuscular hemoglobin (MCH), mean corpuscular hemoglobin concentration (MCHC), red blood cell distribution width (RDW), platelet count (PLT), and differential leukocyte counts.

### Local reactogenicity

The Draize scoring was assessed one week post each vaccination twice a day.

### Statistical analysis

Statistical analyses were performed using SAS software (version 9.4). Longitudinal (MMRM) and peak response data were analyzed using mixed-effects models, as appropriate for the study endpoint. Two complementary modeling approaches were applied: one to compare treatment groups with pairwise comparison and another to compare with control group. Least squares mean, 95% confidence intervals (Cis), and associated p-values were estimated from the fitted models. Multiplicity adjustments were applied to pairwise comparisons when appropriate. Pairwise Spearman correlation analysis was performed across clinical and immunological outcomes using pooled data from all vaccinated animals regardless of vaccine group. Clinical outcomes were summarized using the area under curve (AUC) calculated over the post-challenge period, while immunological responses were assessed at Day 42 or Day 56.

## Results

### Immunogenicity against VACV following vaccination in BALB/c mice

Immunogenicity of the 3 vaccines was initially assessed in BALB/c mice by evaluating anti-VACV immune responses. Mice were vaccinated twice 3-weeks apart (D0 and D21) at a dose of 1×10^7^ PFU by SC route and induced antibody and T cell responses were measured at D42 (Figure 1A). All three vaccines induced both total and neutralizing antibodies (Nab) against VACV WR strain 3 weeks post-second vaccination. In mice treated with TG-MVACEF, TG-MVACL, and MVA-BN, respectively, about 70%, 85% and 90% of animals developed Nabs (Figure 1B) and 90%, 85% and 95% developed total antibodies (Figure 1C). The titers of Nabs were comparable between the three vaccines, with geometric mean titers (GMTs) of 56, 56 and 104 respectively for TG-MVACEF, TG-MVACL, and MVA-BN. No statistically significant differences were observed in pairwise comparisons. In contrast, although seroconversion rates were high in all vaccinated groups, VACV WR-binding antibody titers were significantly lower in TG-MVACEF and TG-MVACL - immunized mice than in MVA-BN - immunized animals based on adjusted pairwise comparisons from the mixed-effects model (p=0.0007 and p=0.002, respectively). GMTs were 485, 559 and 2254 for TG-MVACEF, TG-MVACL, and MVA-BN respectively.

**Figure 1.**
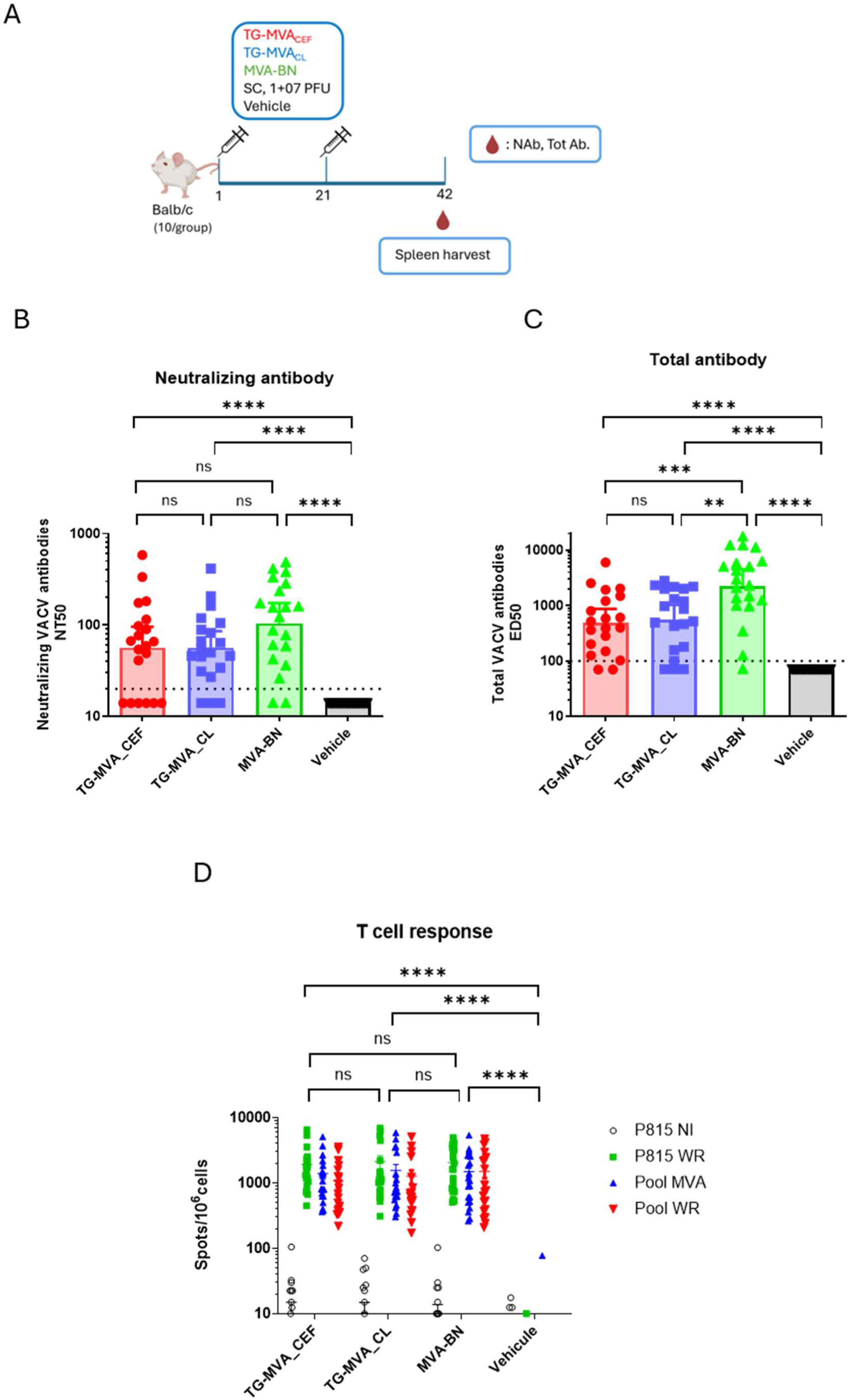
Immunogenicity in BALB/c mice. (A) Study design. Mice (n = 10/group) were immunized twice 3 weeks apart (D0, D21) with 1×10^7^ PFU of the three MVA vaccines or mock immunized with buffer and sera or splenic cells collected at D42 post vaccination. (B) Anti-VACV WR neutralization titers expressed as NT50 for individual animals; (C)Total Anti-VACV WR titers expressed as ED50 for individual animals; (D) IFN-γ ELISpot counts using splenocytes stimulated with MVA or WR-VACV – specific peptides pools or WR-infected cells or uninfected cells. Results are pooled from 2 independant experiments. For (B) and (C) symbols represent individual animals, bars represent the geometric mean +/-95% CI of each group. Dashed lines represent lower limit of detection (LLOD). For (D) Each dot represents an animal. Horizontal and vertical bars are the mean +/-SEM. Significance for panel (B) and (C) were determined by pairwise comparisons of least-squares means estimated from mixed models. For panel (D) Least-squares means were estimated for each group and stimulation combination and pairwise comparisons were adjusted using Tukey’s method **p<0.01, ***p<0.001, ****p<0.0001,ns: not significant.

Splenic T cell responses were examined by IFN-γ ELISpot at D42 following stimulation with MVA- and VACV WR-specific peptides or with WR-infected P815 cells. T cell responses were detected with all 3 vaccines to comparable levels independent of the stimulation conditions (Figure 1D).

Overall, these data indicate that the 3 vaccines induce comparable levels of VACV-specific Nabs and T cell immunity, despite higher binding antibody induction by the MVA-BN.

### Immunogenicity against MPXV in CAST/EiJ mice and survival following intranasal MPXV challenge

CAST/EiJ mice are a well-recognized small-animal model to test antiviral drugs and vaccines against mpox infections owing to their high susceptibility to MPXV challenge and development of lethal disease (28). Using this model, efficacy, and immunogenicity of TG-MVACL, TG-MVACEF and MVA-BN were compared following an intra-nasal mpox challenge with a lethal dose of MPXV clade Ia strain Zaire 79 (Figure 2A). While 100% of control animals (16/16) died by day 8 post-challenge, 100% of vaccinees from each vaccine group were survived till the end of a 14 day-post-challenge follow-up period (Figure 2B). Severe body weight loss was observed in non-vaccinated mice (up to 20%, Figure 2C). In contrast, all vaccinated animals exhibited minor weight loss, reaching a nadir 6-7 days post-challenge (between 4% and 7%), followed by recovery to near-baseline weight by 14 days post-challenge. MPXV Nabs responses were largely undetectable in all groups. Only sporadic responses were observed in a few mice at Day 41, the majority of animals remaining at baseline levels (Figure 3C). These findings indicate a limited and heterogeneous induction of Nabs following vaccination by all 3 vaccines in this model.

**Figure 2.**
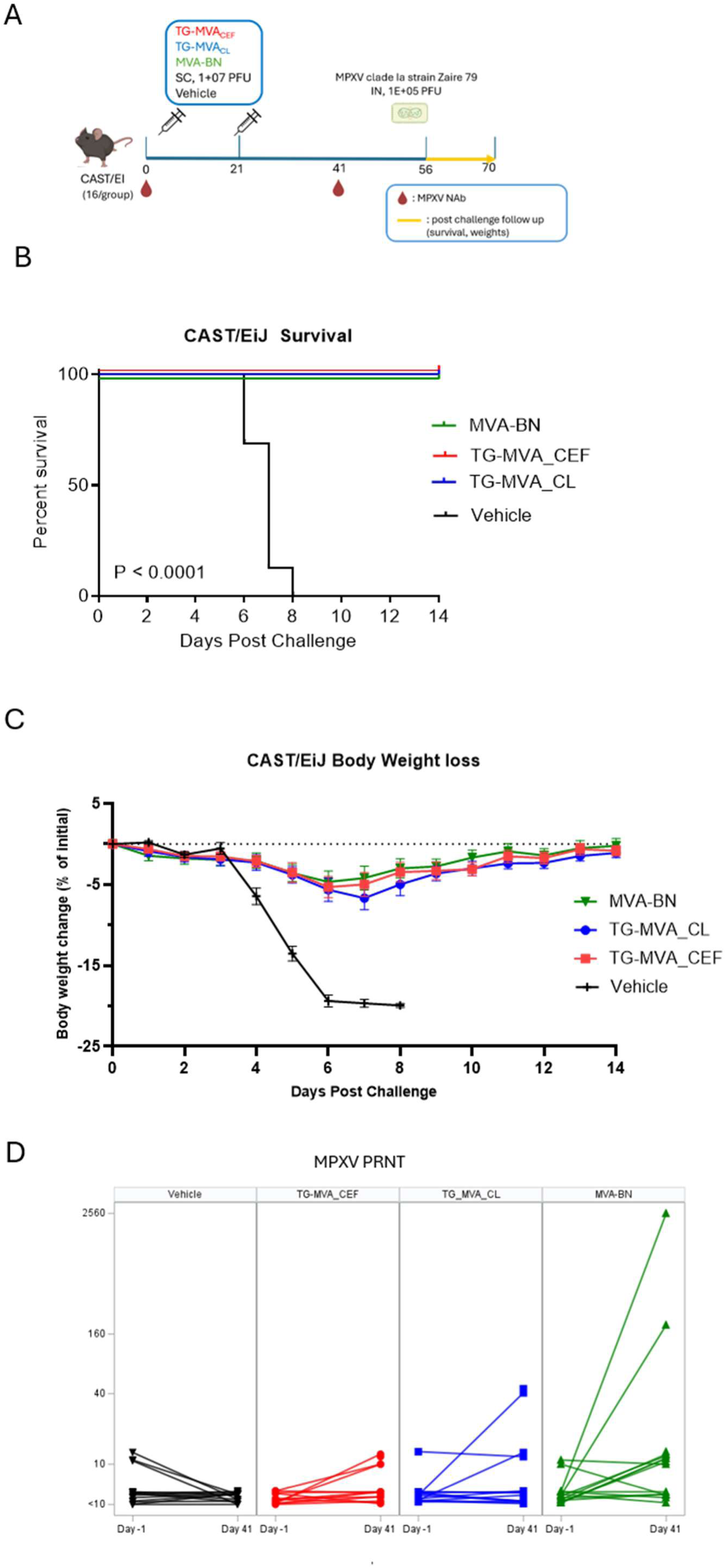
Efficacy and immunogenicity following vaccination and intra-nasal MPXV challenge in CASTE1 mice. (A) Study design. Mice (n=16/group) were immunized twice 3 weeks apart (D0, D21) with the three MVA vaccines or mock immunized with (buffer) and challenged with MPXV Clade Ia (1×10^5^ PFU / intra-nasal) at D56. (B) Survival curves for each experimental group starting at D56 (0 days post-challenge) and ending at D70. Statistical significance was assessed by comparison with the treated groups versus vehicle (log-rank test; *p*<0.05). (C) Weight loss post-challenge. Data represents mean± SEM expressed in percent decrease; (D) Detection of MPXV Nabs post-immunization. Serum samples were collected prior to immunization (D-1) or at Day 41 post-immunization. (D41) and the evolution of the Nab titer at D-1 and D41 is shown.

**Figure 3.**
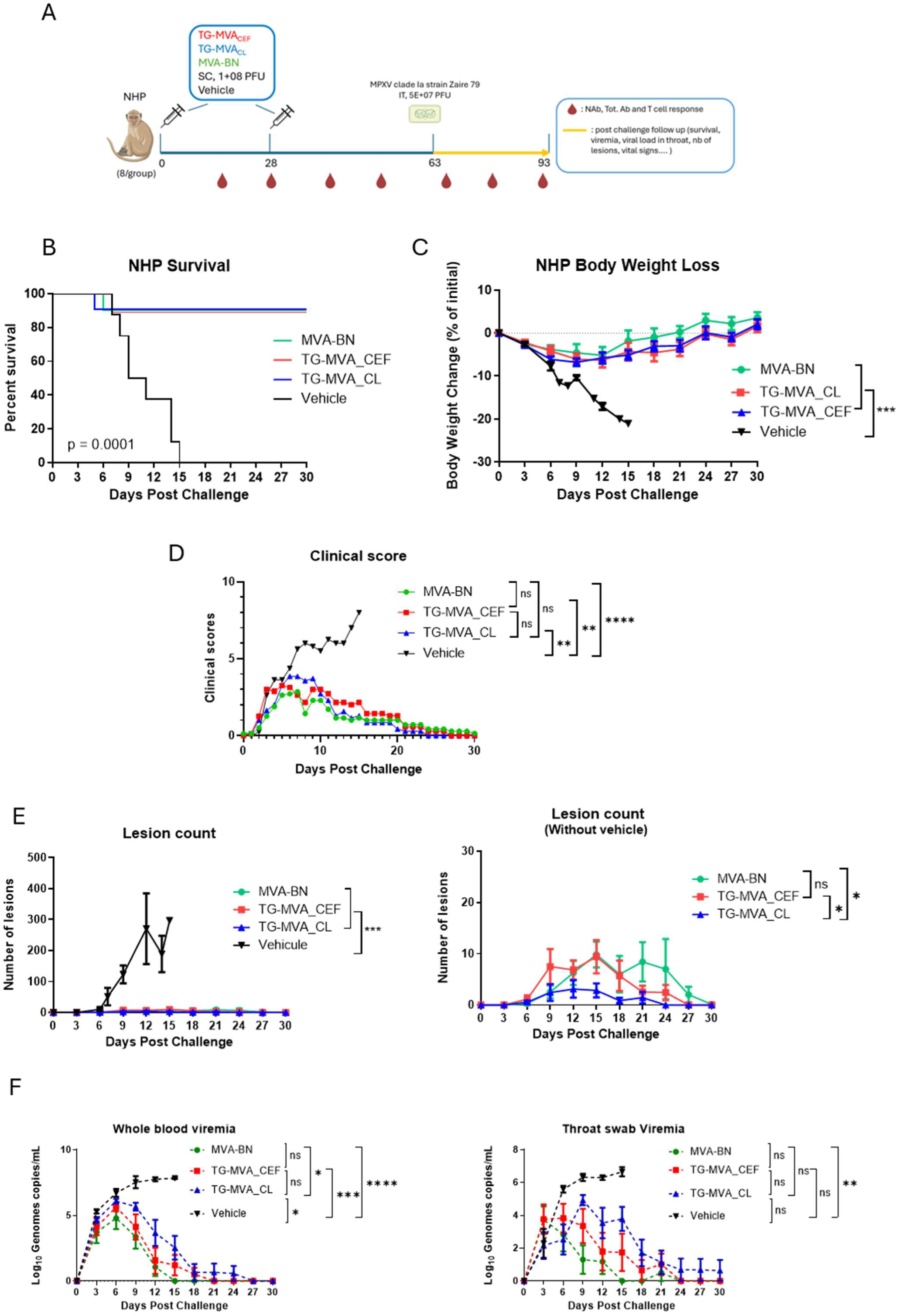
Survival, clinical and virological assessment following vaccination and intra-tracheal MPXV challenge in NHP. (A) Study design. Macaques (n=8/group) were immunized twice 4 weeks apart (D0, D28) with the three MVA vaccines or left untreated (buffer) and challenged with MPXV (5×10^7^ PFU / intra-tracheal) at D63. Samples were taken at different time points for analysis up to 30 days post-challenge. (B) Survival curves for each experimental group starting at D63 (0 days post-challenge) and ending at D93; (C) Weight loss post-challenge. Body weight values for each animal were normalized to its pre-challenge weights on Day 63. Data represents mean ± SEM expressed in percent decrease; (D) Mean clinical scores measuring respiratory, appetite, postural abnormalities and skin lesions (see Materials and Methods). A cumulative clinical score of ≥7 triggered euthanasia decisions. Lines show mean clinical score for the 3 vaccine groups and the control (vehicle) group. (E) Mean lesion count by group over time (mean +/− SEM). Left panel includes the vehicle group (buffer), right panel is a detailed illustration for the 3 vaccine groups; (F) MPXV genome copy numbers were determined from whole blood and throat swabs by real-time qPCR. Data expressed in Log10 MPXV genome copy numbers represents mean +/− SEM for each group. Statistical significance versus the vehicle control group was assessed using the log-rank (Mantel-Cox) test for panel (B). Significance for panel (C), (D), (E) and (F) were determined by pairwise comparisons of least-squares means estimated from mixed models and adjusted using Sidak method. *p<0.05, **p<0.01, ***p<0.001, ****p<0.0001, ns: not significant.

In spite of low and heterogenous development of MPXV NAbs, all 3 vaccines conferred potent and comparable survival against a stringent MPPXV challenge.

### Safety and efficacy following vaccination and intra-tracheal MPXV challenge in NHP

Due to the eradication of smallpox and strict biosafety regulations surrounding variola virus, MPXV is widely accepted as a surrogate virus in non-human primate (NHP) preclinical models for evaluating the efficacy of vaccines against both mpox and smallpox (28). A stringent (100% mortality) intra-tracheal mpox challenge model using the MPXV clade 1a strain Zaire 79 in cynomolgus macaques was used. Animals were randomized in 4 groups of 8 animals each and immunized with the 3 different vaccines or were administered with formulation buffer as control. The schedule of vaccine administration (2 injections 4 weeks apart i.e. D0 and D28), the route of injection (subcutaneous) and the dose per administration (1×10^8^ PFU) reflected conditions used in clinic for the licensed JYNNEOS (MVA-BN) vaccine (Figure 3A).

Across the pre-challenge vaccination period, clinical observations were dominated by transient local injection site findings typical of MVA injection observed 2-4 days after each vaccination. The observed signs included mild injection-site discoloration/erythema, edema, scab formation and swelling. A trend of increased reactogenicity was observed with MVA-BN>TG-MVACL or TG-MVACEF. (Supplementary figure S2).

Hematology data and the clinical chemistry values remained broadly stable during the pre-challenge period, with no evidence of vaccine-related toxicity following administration of TG-MVACL, TG-MVACEF or MVA-BN. No changes in white blood cells, lymphocytes or platelet counts suggestive of a systemic inflammatory response were observed. Liver enzymes and globulin levels remained within the normal range during the pre-challenge period, with no findings suggestive of hepatic impairment or an inflammatory response. (Supplemental figure S2).

A marked survival benefit associated with vaccination was observed compared with the control group, with only 1 death in each vaccine group versus 8/8 in the control group (Figure 3B). After challenge, significant weight loss was observed in the control group, whereas all vaccinated groups exhibited a smaller decrease with a total recovery 24 days post-challenge (Figure 3C). Clinical scores initially increased after challenge in all groups, consistent with development of mpox disease, but the vaccinated groups showed lower and less prolonged clinical severity than vehicle controls (Figure 3D). For both weight loss and clinical score, adjusted pairwise comparisons derived from mixed-effects model showed that each vaccinated group differed significantly from vehicle whereas the vaccinated groups did not differ from one another.

The 3 vaccines elicited strong protection against development of MPXV-induced skin lesions compared with the control group (Figure 3E). By Days 9-12 post-challenge, vehicle-treated animals developed a substantial lesion burden, whereas vaccinated animals showed only limited lesion formation. By 12 days post-challenge, mean lesion counts were 6.9, 3.1 and 6.3 in TG-MVACEF, TG-MVACL, and MVA-BN respectively versus 270.7 in controls. Adjusted pairwise comparisons derived from mixed-effects model indicated that TG-MVACL exhibited significantly lower number of lesion than MVA-BN and TG-MVACEF (p=0.0219 and p=0.0268, respectively). These data indicate that infection was well controlled in vaccinated animals despite stringent challenge conditions. Overall, the clinical profile supports a biologically meaningful vaccine effect in attenuating the course of clinical disease expression.

MPXV viral DNA levels following challenge were also quantified in whole blood and throat swabs to assess molecular evidence of vaccine-mediated control of viral infection and dissemination (Figure 3F). Control animals developed rapid and high-magnitude viremia, with a mean of 5.04E+06 copies/mL 6 days post-challenge. In contrast, all vaccinated animals exhibited significantly attenuated systemic viral burden displaying mean peaks of 4.5E+05, 1.22E+06 and 6.06E+04 copies/mL 6 days post-challenge for TG-MVA_CEF_, TG-MVA_CL_ and MVA-BN, respectively. All vaccinated animals cleared MPXV, with no detectable viremia by 15 to 27 days post-challenge. Adjusted pairwise comparisons derived from mixed-effects model indicated that TG-MVA_CL_ exhibited significantly lower control of viral DNA than MVA-BN (p=0.0160). A greater variability between and within the vaccine groups was observed in the evaluation of viral DNA in throat swab expectedly due to the variability of the collection procedures. A rapid increase in viral load was observed in control animals following challenge with mean of 3.86E+05 copies/mL 6 days post-challenge. In contrast, all vaccinated cohorts exhibited attenuated viral burden in throat swabs, with mean viral load of 6.74E+03, 3.31E+02, and 6.91E+02 copies/mL being respectively observed for TG-MVA_CEF_, TG-MVA_CL_ and MVA-BN 6 days post-challenge. All vaccinated animals cleared MPXV, with no detectable viral burden by 24 days post-challenge, except for one animal vaccinated by TG-MVA_CL_. DNA levels and duration of detection were less pronounced in MVA-BN-vaccinated animals, which was the only group to differ significantly from the control group (p=0.0042) However, no significant difference could be established between the 3 vaccine groups, indicating that the variability in viral DNA detection in throat swabs limits the ability to draw definitive conclusions regarding differences between vaccines for this endpoint.

Taken together, these data demonstrate that although vaccination did not provide sterile immunity, all 3 vaccines enabled control of disease progression from the severe phenotype observed in controls toward markedly attenuated clinical outcomes. Despite small differences in favor of one or the other vaccine for individual parameters, the magnitude of protection was overall comparable between the 3 vaccine candidates.

### Humoral and cellular immune response following vaccination and intra-tracheal MPXV challenge in NHP

Neutralizing antibody responses were measured longitudinally against VACV WR, MPXV Clade Ia and MPXV Clade IIb in the NHP challenge model. No neutralizing antibody responses were detected after the first dose for either vaccine and the peak response after vaccination was detected at Day 42 (14 days after booster immunization) for all 3 vaccines. At Day 42, all vaccinated groups exhibited marked increases in VACV WR-neutralizing titers, with GMTs of 139.8, 227.8 and 191.5 for TG-MVA_CEF_, TG-MVA_CL_ and MVA-BN vaccinated animals respectively, whereas the control group remained below background levels (Figure 4A, left panel). Following MPXV challenge, VACV WR-neutralizing titers increased sharply in all vaccinees, reaching GMTs of 2752.1, 3734.2 and 2736.6 by Day 78 and remained elevated at Day 93. GMTs of MPXV Clade I neutralizing antibodies were 10.3, 21.1 and 25.7 in TG-MVACEF, TG-MVACL and MVA-BN groups respectively at Day 42, with responder frequencies of 4/8, 7/8 and 8/8 while the vehicle control group remained negative (Figure 4A, center panel). By Days 56 and 66, MPXV Clade I-neutralizing titers had contracted toward the assay limit of detection. Despite these modest pre-challenge circulating titers, all vaccinated groups mounted strong recall responses following monkeypox challenge with, GMTs at Day 93 increased to, 330.9, 1850.8 and 528.9 in TG-MVACEF and TG-MVACL and MVA-BN, respectively. Nabs against MPXV Clade II were induced in all vaccinated groups. By Day 42, all vaccinated animals were responders, with GMTs of 29.3, 55.0 and 37.1.for TG-MVACEF, TG-MVACL and MVA-BN groups respectively, while the vehicle group remained near background (1/8 responders). Following challenge, all vaccinated groups mounted clear anamnestic responses, while vehicle control animals remained negative until moribund or terminal euthanasia. Adjusted pairwise comparisons derived from mixed-effects model of the peak response at Day 42 showed that TG-MVACL elicited higher Nab titers than TG-MVACEF for all three target viruses (p=0.037, p<0.0001 and p=0.0005, respectively), whereas TG-MVACL was significantly higher than MVA-BN only for MPXV clade II (p=0.00259).

**Figure 4.**
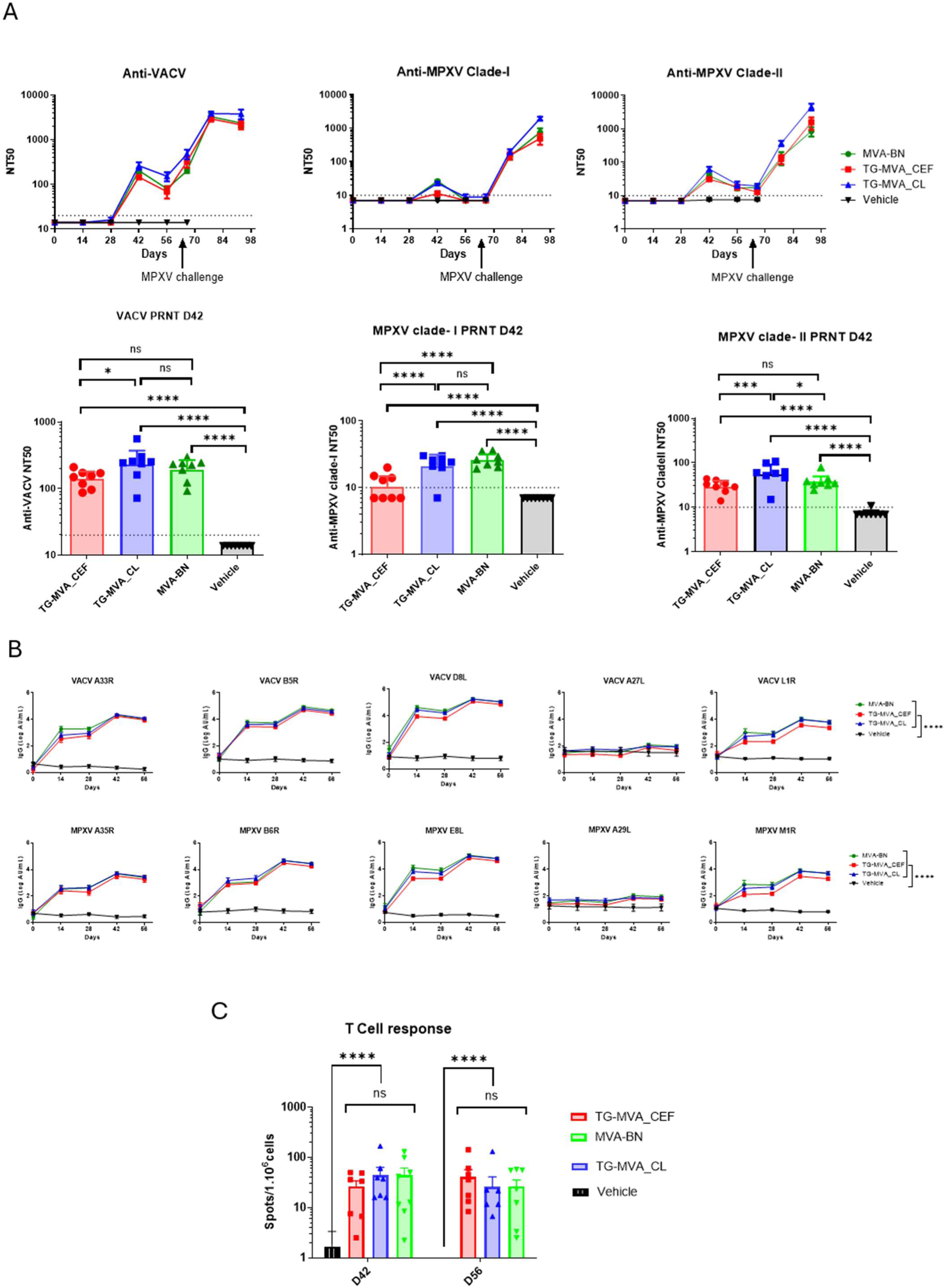
Detection of antibodies and specific T-cells following vaccination and intra-tracheal MPXV challenge in NHP. (A) Detection of VACV WR and MPXV Nabs pre- and post-challenge. PRNT50 assays were performed to determine Nab titers against VACV WR (left panel), MPXV clade-Ia (central panel) and MPXV clade-IIb (left panel). Upper panel showed longitudinal follow-up and lower panel the peak response at D42. Data represents geometric mean +/− 95% CI for each group. Dashed lines represent lower limit of detection (LLOD); (B) Detection of antibodies against VACV- and MPXV – specific antigens by meso scale discovery (MSD). Data represents mean of log-10 transformed values; (C) IFN-g ELISpot counts using PBMCs stimulated with an orthopox peptide pool are plotted for D42 and D56 post-vaccination. Shown are the individual responses (dots) as well as the group mean (bars) +/− S of each group. Significance for panel (A), (B) and (C) were determined by pairwise comparisons of least-squares means estimated from mixed-effect model on log-transformed responses and adjusted using Sidak method. *p<0.05, ***p<0.001, ****p<0.0001, ns: not significant.

In addition to Nabs, circulating vaccine-induced binding antibody responses against orthologous late proteins from VACV and MPXV viral particle, known as vaccine targets (Fogg et al., 2004) were evaluated by MSD prior to challenge (Figure 4B). Across the full antigen panel, all three vaccinated groups developed broad orthopoxvirus-binding antibody responses by D14, which were amplified after the vaccine boost, with a peak response at D42. The vehicle control group remained at or near baseline across all targets. Among VACV antigens (Figure 4B, top panel and Supplementary figure S1), responses were directed against D8L, B5R, A33R and L1R. In contrast, A27L was weakly recognized in all vaccinated groups. This observation is consistent with previous reports showing that A27 encoded by MVA does not elicit a strong antibody response (29–31). Among MPXV antigens, responses were detected against E8L, B6R, M1R and A35R, while A29L showed minimal reactivity (Figure 4B, lower panel and Supplementary Figure S1,). No statistically significant differences were detected among vaccine groups at the peak response time point (Day 42), indicating comparable immune responses regardless of the vaccine administered.

Circulating IFN-γ –producing cells were analysed by ELISpot prior to vaccination (D-3) and on D42 and 56 post-vaccination using a pan-poxviridae peptide pool. All 3 vaccines induced comparable T-cell responses (Figure 4D). However, no statistical difference could be established between the 3 vaccines at the two time points tested.

Taken together, these findings indicate that MVA-BN, TG-MVA_CEF_ and TG-MVA_CL_ induced comparable, broad orthopoxvirus B and T-cell responses in the NHP model, in addition to comparable levels of protection against clinical manifestations of the disease.

A correlation analysis was performed to determine the relationships between immunological, virological and clinical parameters in NHPs (Supplementary Figure S3). A moderate inverse correlation was observed between VACV-neutralizing antibody titers and lesion counts (ρ = −0.444 and ρ = −0.490 at D42 and D56, respectively; p < 0.05). Cellular responses measured at D42 were also moderately and negatively correlated with the area under the curve (AUC) of throat viral DNA load (ρ = −0.429, p < 0.05). Similarly, several MPXV- and VACV-specific binding antibody responses (A29L, A35R, M1R, A33R, and L1R) showed inverse correlations with throat viral load AUC (ρ ranging from −0.405 to −0.478; p < 0.05). Clinical disease severity, assessed by the AUC of the clinical score, was moderately correlated with both throat and blood viral load AUCs (ρ = 0.498 and ρ = 0.449, respectively; p < 0.05). Consistent with the coordinated induction of humoral immunity, moderate to strong correlations were observed among MPXV- and VACV-specific antibody responses, whereas correlations between binding and neutralizing antibody responses were generally of moderate magnitude. Overall, these findings suggest that both vaccine-induced humoral and cellular immune responses contribute to protection against MPXV challenge. Higher antibody titers and stronger T-cell responses were associated with reduced viral replication and disease severity. Nevertheless, the moderate magnitude of the observed correlations suggests that protection is likely multifactorial and cannot be attributed to a single immune parameter, supporting the contribution of complementary immune mechanisms to vaccine-mediated protection. Furthermore, as the analysis was performed on pooled data from all vaccinated animals irrespective of vaccine group, these associations should be interpreted as general indicators of protection rather than vaccine-specific correlates.

## Discussion

MVA-BN (JYNNEOS/IMVANEX/IMVAMUNE) has served as a clinically relevant benchmark in preventive vaccination against smallpox and more recently mpox infection since its wide use during the 2022 outbreak (18, 32, 33). Yet, the relatively low vaccine yields obtained following manufacturing using the conventional CEF-based culture system may be a limiting factor in ensuring supply and stockpiling notably in anticipation of new orthopoxvirus outbreaks (34).

This study describes the preclinical evaluation of a novel MVA-based pox vaccine TG-MVA_CL_, produced in the AGE1.CR.pIX cell line and was principally designed for biological comparability to the licensed MVA-BN vaccine and to support the value of a standardized and scalable manufacturing process.TG-MVA_CL_ was compared to TG-MVA_CEF_, its counterpart produced in the current reference CEF manufacturing process, and to the licensed MVA-BN, also produced in CEF substrate. The aim was to assess the impact of the transition in manufacturing on vaccine immunogenicity, protective efficacy and safety and provide a benchmark with the licensed comparator.

We performed a multi-endpoint evaluation in three preclinical models, using BALB/c mice for initial assessment of immunogenicity and two lethal MPXV challenges with the reference clade Ia strain Zaire 79 in CAST/EiJ mice and NHPs to test the prophylactic efficacy of the three MVA vaccines. Overall, TG-MVA_CL_ retained the principal immunological and protective properties observed with CEF-produced MVA vaccines and showed a similar safety profile typical of MVA vaccines. In BALB/c, all three vaccines elicited comparable levels of VACV Nabs and T cell responses after a two-dose regimen, despite higher levels of total VACV antibodies for MVA-BN. In CAST/EiJ mice, all three vaccines provided 100% protection against mortality and comparable reduction in weight loss after challenge, even though Nabs against the challenge virus were only detected in a minority of animals after vaccination. In NHPs, all three vaccines protected 7/8 animals from lethal challenge, concordant with survival rates reported with MVA-BN in intratracheal MPXV challenged studies in NHP (80-100% survival (35).

Beyond mortality, real-life vaccine effectiveness provided by the MVA-BN is typically measured in terms of clinically meaningful protection against mpox disease (Deputy et al., 2023; Rao et al., 2025; Rosenberg et al., 2023). Tracking survival, lesions and viremia after challenge constitute key outcomes used in contemporary evaluation of next-generation poxvirus vaccine candidates (36–38). An important measure is that of skin lesions, the skin being a major end-organ readout of systemic spread in mpox. In NHPs, the model most closely related to human disease, MVA-BN, TG-MVACEF and TG-MVACL provided strong control of lesions both in terms of number and duration, together with decreased clinical scores and weight loss. TG-MVACL exhibited significantly lower number of lesion than MVA-BN and TG-MVACEF. Decreased of circulating viral DNA, a consistent signature of improved control of dissemination, is often associated with reduced lesion burden (39). All three vaccines substantially reduced blood viral DNA relative to controls, but TG-MVACL showed a higher systemic viral DNA burden than MVA-BN. A similar pattern was observed in throat swabs, although variability associated with sampling was substantial and only MVA-BN differed significantly from controls for this endpoint. Nonetheless, these observations cannot be interpreted in isolation from clinical outcomes, and the less favorable viral DNA profile for TG-MVACL did not translate into detectable differences in survival, recovery of body weight, development of clinical disease, or lesion control relative to the other vaccinated groups. qPCR measures viral genomic material rather than infectious virus and therefore does not directly establish differences in infectious viral burden or transmission potential.

Unlike other viral diseases, where specific immune thresholds are known to confer protection against clinical manifestations, the correlates of protection for smallpox and mpox-mediated disease are not clearly established. Neutralizing antibodies are considered the most relevant parameter because of the functional nature of the assay and because NHP vaccine studies have pointed to a critical role of neutralizing antibodies rather than cell-mediated immunity in survival (40, 30). However, these studies were based on models of intravenous challenge in which target of infection and mediators of protection may be different from the natural skin/mucosal route of exposure. In humans, protection is expected to be multifactorial and to depend on the duration after initial vaccination, with both humoral and cellular responses playing a role.

Measuring VACV-specific Nabs remains the most accepted way to evaluate protective immunity against both smallpox and mpox infections. Geometric mean titer of VACV Nabs has for example been the key endpoint in a recent clinical study aiming at demonstrating non-inferiority of fractional dosing regimens of the MVA-BN using the ID route of administration compared to the standard subcutaneous (SC) route (41). This study demonstrates that the three MVAs induce comparable kinetics and titers of anti-VACV Nabs both in mice (BALB/c) and NHP. In human, MVA-BN was shown to induce MPXV-specific neutralizing antibodies albeit to low and transient levels (42, 43). In NHPs, TG-MVACL demonstrated substantial cross-reactive neutralizing activity against MPXV clades I and II and comparable recall response was equally observed for the three vaccines post-challenge confirming an efficient priming. At the post-boost peak, TG-MVACL responses were equivalent to MVA-BN for clade I MPXV neutralization, while clade II neutralizing responses were significantly higher with TG-MVACL than with either TG-MVACEF or MVA-BN. Interestingly, in the CAST/EiJ model, neutralizing antibodies against MPXV clade I were measurable in only a subset of vaccinated animals. Nevertheless, all three vaccine groups were fully protected. This suggests that the mechanisms of induction of Nabs may differ in mice and NHP models, and that protection induced by MVA is likely to reflect the integrated contribution of multiple immune mechanisms.

All three vaccines also induced in NHPs broad binding antibody responses to orthologous VACV and MPXV antigens associated with both intracellular mature virions and extracellular enveloped virions, such as D8L/E8L, L1R/M1R, B5R/B6R, and A33R/A35R. These antigens are targets of protective immunity (44) and have recently been used in the development of new generation of mpox vaccines (45, 38, 36).

Finally, all three vaccines induced comparable orthopox-specific T cell responses following vaccination in both mice (BALB/c) and primates. Despite heterogeneity among individual animals and modest differences in the kinetics of peak responses, no significant differences between the three vaccines were observed at the evaluated time points. Albeit preliminary the T-cell analysis reinforces the finding that immunogenicity of the three MVAs is overall comparable.

Furthermore, the head-to-head non-clinical safety comparison conducted pre-challenge with the three MVA vaccines across the three animal models did not reveal any differences in local tolerance, clinical observations, hematology and clinical chemistry parameters. The safety profile observed with TG-MVACL was consistent with the extensive non-clinical and clinical experience accumulated with MVA-based vaccines. Specifically, the safety profile of TG-MVACL aligns with the good clinical safety profile reported for recombinant MVA vaccines produced in the AGE1.CR.pIX cell line (46, 23, 24). In addition, given that excessive immune stimulation may be associated with immunotoxicity, the comparable immunogenicity observed across the three vaccines provides further reassurance that the manufacturing process did not result in an increased toxicological risk.

Several limitations should be considered when interpreting these findings. Although animal challenge models provide valuable information on vaccine-induced protection, they do not fully recapitulate human mpox infection and cannot directly predict clinical vaccine effectiveness. In addition, an established immune correlate of protection against mpox in humans is currently lacking, limiting the extrapolation of immunogenicity findings to clinical efficacy. The challenge routes and inoculum doses used, particularly in non-human primates, were intentionally stringent and may not reflect typical human exposure conditions. Furthermore, protection was evaluated in a limited number of animal species and against specific MPXV challenge strains, which may not capture the full diversity of potential exposure scenarios. The interval between vaccination and challenge was predefined and may not fully reflect the variability in timing between vaccination and exposure observed in real-world settings. Finally, the duration of follow-up did not allow evaluation of the long-term durability of vaccine-induced immunity, which is an important parameter in vaccine protection and will require further investigation.

## Conclusion

The present integrated assessment demonstrates that the transition of TG-MVA production from CEFs to the AGE1.CR.pIX cell line did not adversely affect the immunogenicity, protective efficacy, or safety profile of the vaccine. Across the non-clinical studies conducted, TG-MVA vaccines showed comparable performance to the licensed MVA-BN vaccine, despite some minor model- or endpoint-specific differences. Collectively, these findings support the continued clinical development of TG-MVA_CL_ for smallpox and mpox prevention and demonstrate that transition to a cell-line-based manufacturing process can be achieved without altering the key biological and protective properties of the vaccine, while strengthening the long-term sustainability and scalability of vaccine manufacturing.

## Acknowledgments

We thank Julie Ruhl and Sylvain Robin (Transgene) for manufacturing the TG-MVA_CEF_ batch. The TG-MVA_CL_ batch was produced by Reithera under the supervision of Martine Marigliano (Transgene). We are grateful to Vincent Bataille (Transgene) for the procurement of MVA-BN. We also thank Laurence Laruelle and Bérangère Bastien (Transgene) for reviewing the data and performing some statistical analyses; Virginie Nourtier (Transgene) for assistance in ELISpot assay; our colleagues at BIOQUAL, Southern Research and Reithera for their support.

## Author Contributions

Conceptualization: NS, JM, CS, GI Investigation: VK, PK, CZ, SS, BC, NS, JM. Formal analysis: HM, BC, SS, CS, KB, NS. Writing-original draft: NS, GI, CS Writing-revised draft: NS, CS, GI, KBH, HM, JM. Visualization: NS, HM, CS, Supervision: JM, NS, CS. All authors revised the manuscript and approved the manuscript for submission.

## Data availability statement

The data that support the findings of this study are available from the corresponding author, (NS), upon reasonable request.

## Declaration of Generative AI use

The authors declared that generative AI was used in the creation of this manuscript. The authors utilized Microsoft Copilot (Microsoft Corporation, Redmond, WA, USA), an AI-powered assistant, to assist with grammar checking, proofreading, and language editing of this manuscript. All scientific content, data, interpretations, and conclusions were generated and verified solely by the authors

