## Supplemental figures for "A scalable cell line-derived MVA vaccine induces robust immunogenicity and confers protection against monkeypox virus in preclinical models"

### Supplementary Figure S1

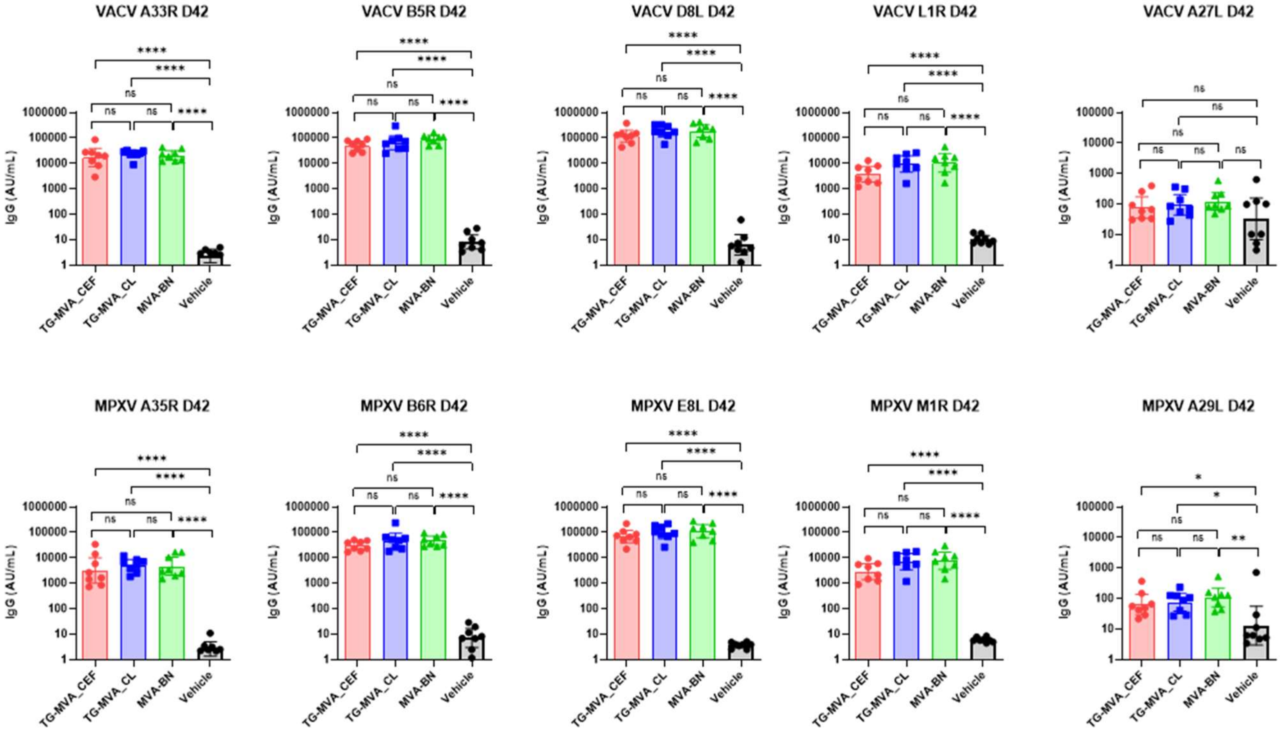


**Figure S1 Detection of antibodies against VACV- and MPXV – specific antigens by meso scale discovery (MSD) at D42**

The data are expressed in arbitrary units (arb. unit./mL). Symbols represent individual animal, bars represent the geometric mean +/- 95% CI of each group. Significance was determined by pairwise comparisons of least-squares means estimated from mixed-effect model on log-transformed responses and adjusted using Sidak method. *$p<0.05$, **$p<0.01$, ***$p<0.001$, ****$p<0.0001$, ns: not significant.

.

### Supplementary Figure S2

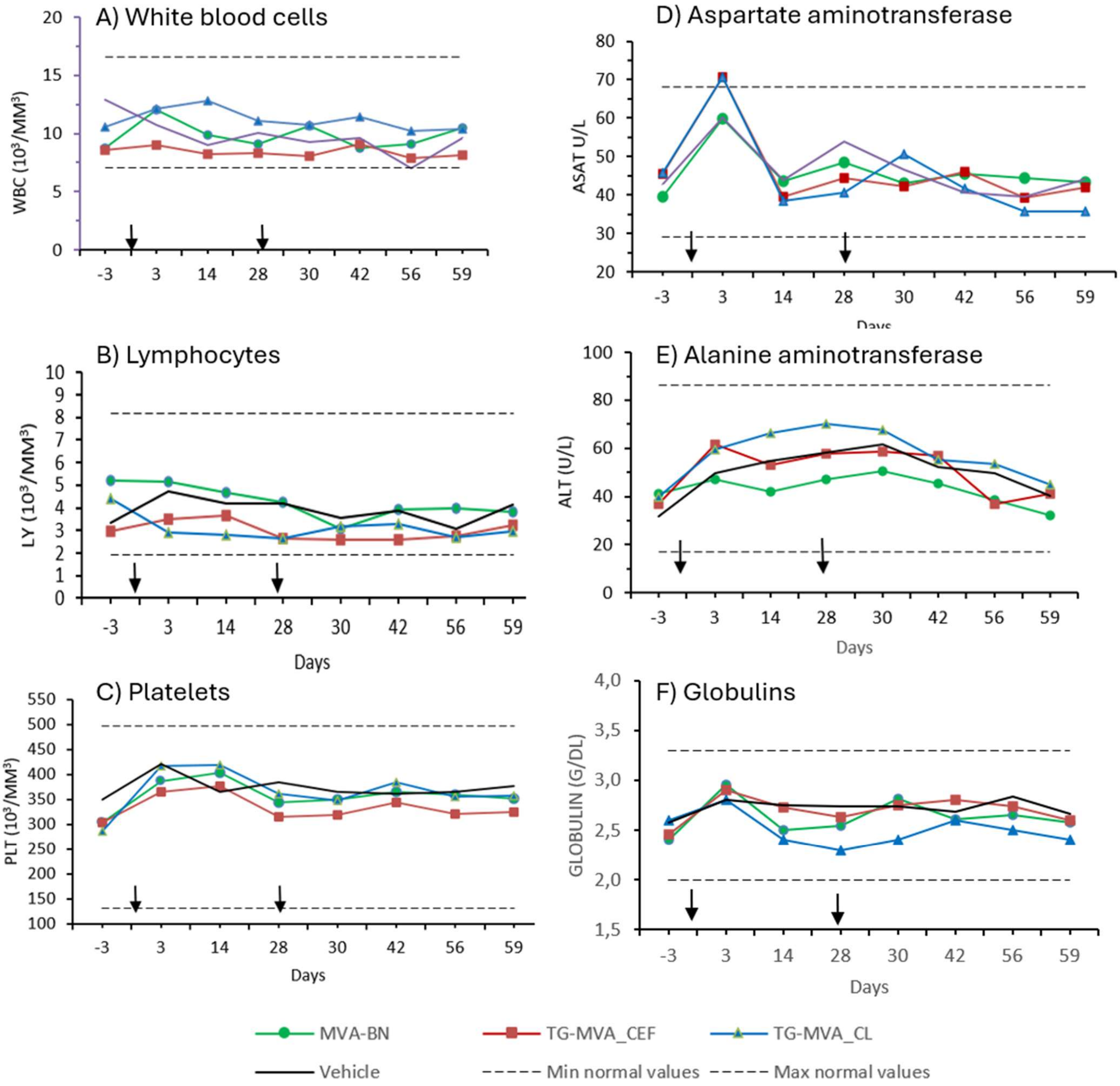


#### G) Draize score

| | Days | MVA-BN | TG-MVA_CEF | TG-MVA_CL | Vehicle |
|---|---|---|---|---|---|
| 1st Dose | 0 | 0 | 0 | 0 | 0 |
| | 1 | 1 | 0,3 | 0,4 | 0 |
| | 2 | 1,3 | 0,8 | 0,8 | 0 |
| | 3 | 1,3 | 0,6 | 0,6 | 0 |
| | 4 | 0,3 | 0,1 | 0 | 0 |
| | 5 | 0 | 0 | 0 | 0 |
| | 6 | 0 | 0,1 | 0 | 0 |
| | 7 | 0,4 | 0,1 | 0,1 | 0 |
| 2nd Dose | 28 | 0 | 0 | 0 | 0 |
| | 29 | 1,1 | 0,6 | 0,5 | 0 |
| | 30 | 1,3 | 0,8 | 1,3 | 0 |
| | 31 | 1 | 0,1 | 0,6 | 0 |
| | 32 | 0,9 | 0,1 | 0,6 | 0 |
| | 33 | 0,1 | 0 | 0,5 | 0 |
| | 34 | 0,1 | 0 | 0,3 | 0 |
| | 35 | 0 | 0 | 0,1 | 0 |

| Draize scoring | |
|---|---|
| 0 | no reaction |
| 1 | slight |
| 2 | mild |
| 3 | moderate |
| 4 | severe |

**Figure S2: Hematology, clinical chemistry and injection-site reactogenicity following vaccination with MVA-BN, TG-MVA_CEF or TG-MVA_CL in macaques.** Mean white blood cell counts (A), lymphocyte counts (B), platelet counts (C), aspartate aminotransferase (AST) levels (D), alanine aminotransferase (ALT) levels (E), and globulin concentrations (F) were determined at the indicated time points following administration of two vaccine doses (indicated by the black arrows). Dashed lines indicate the normal reference range limits. Injection-site reactogenicity was assessed using the Draize scoring system (G) and is shown as mean scores for each treatment group during Days 0–7 after the first dose and Days 28–35 after the second dose. Scores were graded on a scale from 0 (no reaction) to 4 (severe reaction). Vehicle-treated animals served as controls.

### Supplementary Figure S3

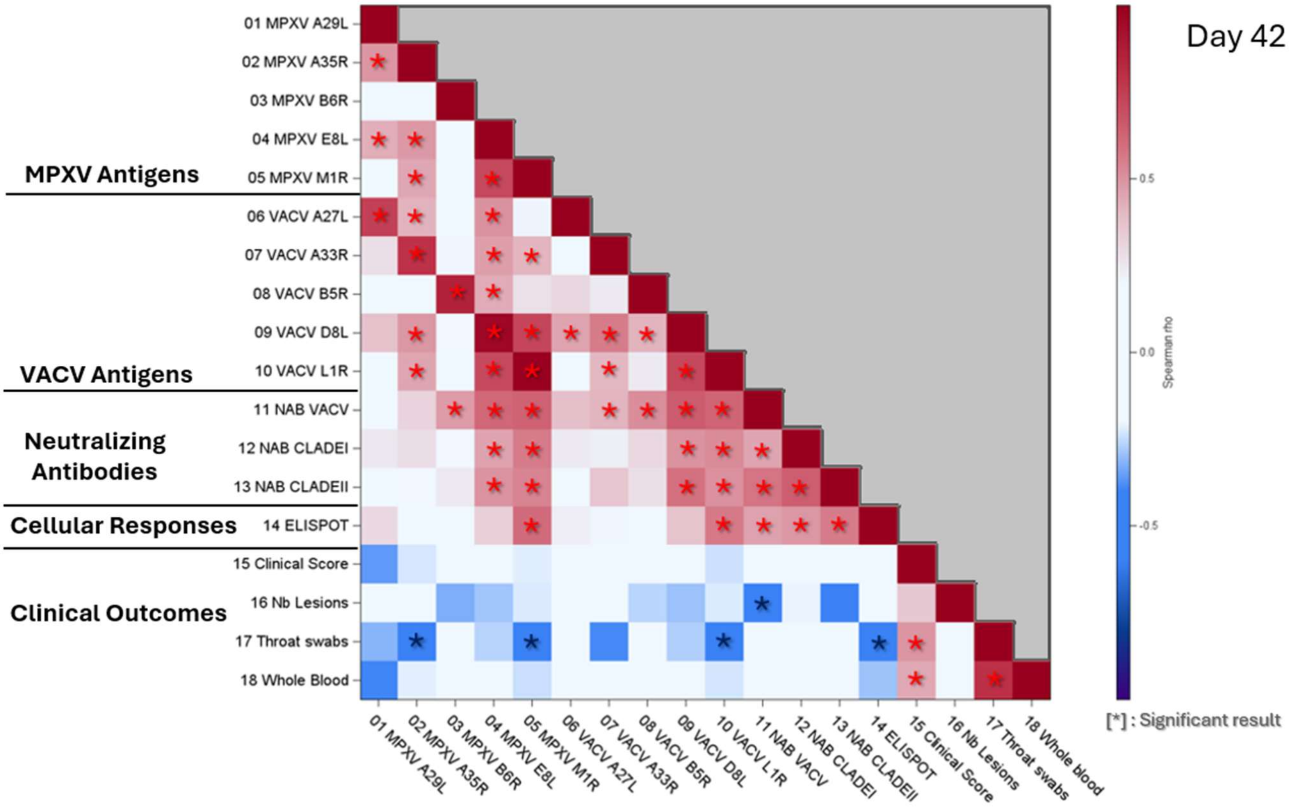



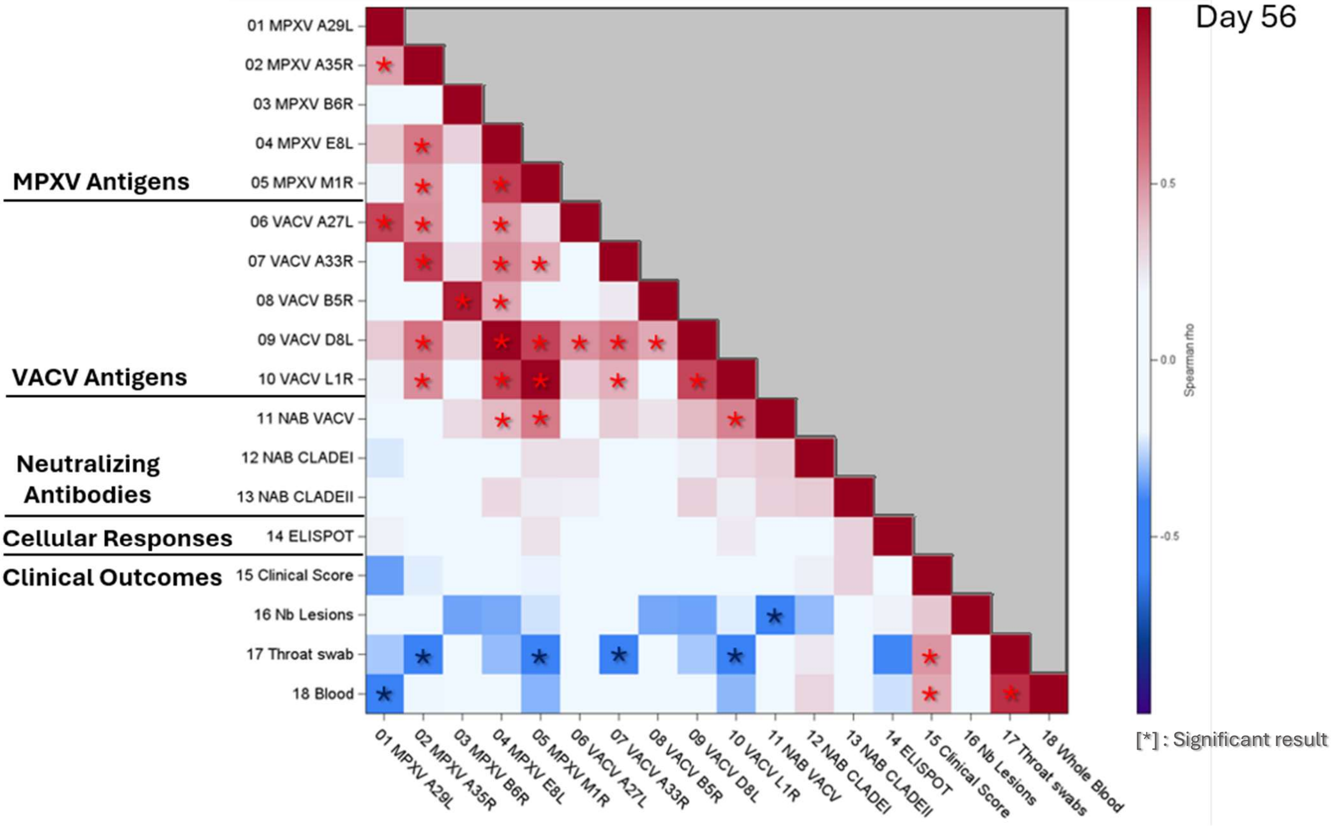

#### Figure S3: Correlation analysis between infection parameters and immune response parameters before the MPXV challenge

Spearman correlation matrix showing the association between humoral and cellular parameters measured before challenge (Day 42 -56) and virological parameters measured after the MPXV challenge. For lesion counts, blood viral load and throat viral load the area under the curve (AUC) was used for analysis. Positive correlations are shown in red and negative correlations in blue, with color intensity reflecting the magnitude of Spearman's correlation coefficient ($\rho$). Significance was determined by Pairwise Spearman correlation. * $p<0.05$
